# A curated atlas of protein binder candidates, assay labels and predicted interfaces

**DOI:** 10.64898/2026.12.23.776405

**Authors:** Le Yu, Yifei Feng, Zheyu Wu, Xin Gao, Yan Lou

## Abstract

Evaluating and training AI-driven protein binder design models requires standardized experimental benchmarks, yet public datasets frequently conflate disparate assay endpoints, molecular scaffolds, sampling ratios, and cross-release duplicates. Here, we present a curated, quality-controlled atlas of 22,690 binder candidates across 52 targets from nine public releases. To eliminate endpoint and scaffold confounding, the atlas segregates 12,000 functional CAR-T records from 10,690 binding-assay records and removes contaminating nanobodies, scFvs, peptides, and other non-minibinder scaffolds, yielding a de-contaminated primary benchmark of 7,143 experimentally tested minibinders (1,459 positive, 5,684 negative; 20.43% positive). A separately assembled structure-linked layer comprises 5,109 designs (5,054 with structural models for contact extraction; 4,989 with binding labels, 748 positive), organizing predicted target-side contacts within 5 Å into 421 target-resolved interface clusters. By explicitly auditing entity reclassifications, exact-sequence overlaps, fixed-ratio sampling cohorts, and task-level confounders, this resource provides a transparent, leakage-aware foundation for benchmarking binder-scoring models and conducting rigorous interface-level analyses in de novo protein design.

## Background & Summary

Binder-design campaigns now release large numbers of computationally designed proteins. Structure-based design, diffusion, inverse folding and integrated pipelines have grown from single demonstrations into campaigns that test tens of thousands of designs ^1–4^. Many releases include binding labels, negative results, sequences and, in some cases, predicted structures ^5–10^. Negative and untested designs are especially useful: they can reveal features shared by all designs rather than those linked to binding success.

These data are not directly comparable. Sources differ in what was measured (binding by surface plasmon resonance, biolayer interferometry, yeast surface display / fluorescence-activated cell sorting [YSD/FACS], cell-based assays or functional enrichment), how the target was constructed, which negative controls were used, which molecular scaffolds were included (de novo miniproteins versus nanobodies, single-chain variable fragments [scFvs] and peptides), and whether the report contains a complete testing denominator. One sequence may be tested against several targets, and the same sequence can appear in more than one release. Some source groups contain a fixed positive:negative ratio. Partial labels, unlabeled records and non-miniprotein constructs add further layers. Pooling such data can mislead unless the record type, entity class, label type, sampling design and provenance are kept explicit. Benchmarks of monomeric design success and developability endpoints also show that computational scores transfer only partly to experimental outcomes ^11,12^; binding-specific benchmarks remain sparse.

Existing resources address parts of this problem. The Anthropic Claude binder-design release provides designs, final binding labels and, for a subset, Fc-fusion expression and size-exclusion chromatography (SEC) data ^5^. The Overath meta-analysis assembles experimentally characterized binder-target complexes ^6^. ProteinBase and the Adaptyv competitions report designs and assays ^7,8^, and the Twist Bits to Binders competition adds a large functional CAR-T dataset ^9^. These resources differ in the questions they were designed to answer. A unified resource should preserve those differences.

This Data Descriptor describes a curated, label-aware atlas of 22,690 records from nine sources and 52 targets, with explicit entity types. The label layer separates 12,000 Twist CAR-T functional records from 10,690 binding-assay records and reconciles 9,342 records with final binding labels into 7,143 labels in the primary tested-minibinder binary-label set, 2,194 non-minibinder final labels (other scaffolds, peptides, nanobodies/VHHs and scFvs) and five untested minibinder records outside that set. A separately assembled structure-linked layer contains 5,109 designs with source-supported predicted complexes or contact annotations, including 5,054 models used for target– and binder-side contact extraction and 55 source-annotation-only designs; 5,107 designs have at least one target-side heavy-atom contact within 5 Å, and 4,989 have binding labels (748 positive). Target-side contact sets across all 5,109 designs form 421 target-resolved interface clusters. The resource also provides derived tables for entity-type quality-control provenance, sequence overlap, fixed-ratio source groups, label availability, corrected residue-level hotspot enrichment and the composition of tasks and interface bins. The 12,000 CAR-T functional records are kept as a distinct layer because public releases mix functional enrichment with binding assays, and combining the two conflates distinct experimental endpoints and distorts apparent binding rates.

The atlas is intended for transparent reuse. It enables users to audit denominators, entity classes, sampling design, and task composition, compare outcomes across sources, and reuse label, contact, and interface annotations under explicit definitions. Binding-positive fractions reflect source sampling and target context rather than intrinsic designability. All interface annotations represent model-derived predictions, and the task-aware comparisons and interface-bin tests serve as data-quality checks rather than biological claims about individual targets or epitopes.

## Methods

### Source data and record construction

The atlas combines nine public sources: Anthropic Claude binder design ^5^, Anthropic scorpion-toxin binder design ^10^, Overath 2025 meta-analysis ^6^, ProteinBase ^7^, Adaptyv EGFR R1 and R2 competitions and post-competition release ^8^, Twist Bits to Binders CAR-T release ^9^, and BoltzGen-Adaptyv records ^13^. Source versions, URLs and access dates are documented in Supplementary Table S4. Records were standardized to a common English-language schema with record identifiers, source name, target name, binder sequence, binder length, binding label, label type, experimental assay description, expression host or method, audited entity type, original pre-audit entity type, entity reclassification reason, Twist CAR-T four-class call, and quality-control flags. All retained binder sequences are canonical uppercase strings of the 20 standard amino acids. Upstream consolidation removed 7 empty sequences and 196 sequences shorter than 20 residues, so all retained sequences are 20–250 residues. The curated record table contains 95 records shorter than 30 residues (61 minibinder, 27 peptide and 7 other); no 30-residue length cutoff is imposed on the curated record table.

Target names were harmonized across releases. Exact sequence matching between Overath and ProteinBase was performed on uppercase sequence strings against the full 4,280-design ProteinBase release. The 4,060 target-level ProteinBase records derive from 3,511 unique designs; 769 full-release designs are not represented, comprising 677 nanobody/scFv/Affibody designs excluded from the minibinder layer and 92 additional designs absent from the target-level records. The retained layer contains 325 of the 345 matched Overath sequences; 20 matched ProteinBase designs are absent from that layer. The overlap provenance table records this difference. Provenance fields allow records to be traced to their source release.

## Entity-type de-contamination and CAR-T label correction

During pre-release validation against upstream ProteinBase source tables and their design-class annotations, a reference nanobody collection (24,031 unique VHH sequences: 22,850 ANDD sequences plus 1,553 SAbDab2 sequences, with 372 shared), and canonical immunoglobulin framework/linker motifs, we identified and corrected two upstream consolidation defects while preserving all 22,690 curated records:

### 1. Entity-type de-contamination across non-ProteinBase sources

Because ProteinBase removed nanobody and scFv entries prior to cross-source deduplication while other competition loaders assigned every record to the minibinder class unconditionally, non-minibinder antibodies and scaffolds survived deduplication under Adaptyv and BoltzGen labels. Across the curated record table, we reclassified 591 records (documented row by row in the accompanying entity-conflict resolution table and summarized in the before-and-after entity audit table): (i) 310 exact sequence matches to excluded ProteinBase nanobody (261 reclassified as VHH) or scFv (49 reclassified as scFv) records (269 originally in the primary set: 244 VHH, 25 scFv; 41 outside it); (ii) 22 non-ProteinBase BoltzGen-Adaptyv designs whose identifiers mark them as nanobodies (all 22 positive, carrying 4/4 canonical Ig/VHH framework motifs and 78.4–88.8% global sequence identity to the reference nanobody collection, reclassified as VHH); (iii) 27 non-ProteinBase records matching ProteinBase other (22 reclassified as other) or peptide (5 reclassified as peptide) entries, all originally in the primary set (19 Anthropic scorpion-toxin, 4 Adaptyv R2, 2 Adaptyv R1, 2 BoltzGen); (iv) 230 non-ProteinBase Adaptyv EGFR post-competition unlabeled records with canonical Ig-fold or scFv linker motifs (174 reclassified as VHH and 56 as scFv; a further 12 Adaptyv post-competition scFv records are exact matches counted under item i, giving 242 for this source); and (v) 2 ProteinBase records explicitly labeled as VHH designs moved from other to VHH. Together, 318 records (291 confirmed VHH/scFv plus 27 ProteinBase other/peptide) were removed from the primary tested-minibinder binary set (7,461 → 7,143). Within the 269 ProteinBase-matched conflicts, one Adaptyv R1 nanobody also showed a cross-source label discrepancy (0 in the R1 summary table versus mixed true/false replicates in ProteinBase); this record is now classified as VHH outside the primary set and flagged in the accompanying audit records.

### 2. Twist CAR-T four-class label fidelity

Upstream consolidation initially treated all 873 significant rows in the 12,000-design screen as binary positives without separating direction, conflating 166 significantly depleted (Down) constructs with 707 significantly enriched (Up) constructs. We reconciled all 12,000 Twist records against the full per-design results table and stored the complete four-class functional outcome (Up = 707, Down = 166, Not Sig = 5,941, Not Recovered = 5,186), with the binary binding label set to null for every CAR-T record and depleted (Down) constructs additionally flagged as depleted-down in the quality-control fields.

## Label hierarchy and primary binary-label set

We separated Twist CAR-T functional records (12,000) from binding-assay records (10,690). Among binding-assay records, we distinguished those with a final binding label (9,342) from those without one (1,348). Functional CAR-T labels were never combined with binding labels. The primary binary-label set comprises tested minibinder records (records classified as minibinders and flagged as tested) with a non-missing binary binding label (7,143 records: 1,459 positive, 5,684 negative; 20.43% positive). These labels derive from direct biophysical binding assays (surface plasmon resonance [SPR], biolayer interferometry [BLI], or vendor-integrated multi-assay calls in Anthropic and ProteinBase) together with the Overath 2025 meta-analysis (3,324 records, 46.5% of the primary set), which integrates heterogeneous experimental readouts spanning both direct biophysical assays and high-throughput yeast surface display / FACS sorting campaigns (such as the Cao et al. FGFR2 library; assay modalities are summarized in the accompanying audit tables). Non-minibinder records with final binding labels (2,194: 1,471 other, 430 peptide, 268 VHH, 25 scFv) and five untested Latent GDF-8 minibinder records carrying source negative calls remained outside the primary set. The 120 Mature GDF-8 records without a final binding label were kept as unlabeled. Hard-negative and functional-negative annotations, expression labels, assay types and quality-control flags were kept as separate fields and were not collapsed into the binding label. The 1,348 binding-assay records without a final label included 1,327 untested records and 21 tested records without a final label. Label status, not test status, defined this class.

## Structure linking, contacts and interface clustering

Structure-linked designs come from the Anthropic Claude binder-design release and the Overath 2025 meta-analysis and have either source-supported predicted complexes or interface-contact annotations. The layer contains 5,109 designs: 1,440 from Anthropic Claude and 3,669 from Overath (zero VHH/scFv contamination occurred in this layer, because it excludes Adaptyv competition and BoltzGen sources). The Anthropic Claude designs have two design-model labels (900 Mythos Preview and 540 Opus 4.8) and three campaign labels (840 multi-target, 570 single-target and 30 single-target supplementary). For the cross-task comparison, 13 labeled targets appeared in all three tasks (Mythos Preview single-target, Mythos Preview multi-target and Opus 4.8 multi-target), with 30 designs per target in each task. The Opus 4.8 single-target and supplementary branches cover only Mature GDF-8, Latent GDF-8 and TNFα; they were not used in the three-task comparison. The separate Anthropic scorpion-toxin release was excluded from the structure layer because it uses different toxins, constructs and assay formats; it contributes only to the label layer. Chains were assigned to binder and target roles from source metadata and sequence checks.

Of the 5,109 structure-linked designs, **5,107 have at least one target-side heavy-atom contact within 5 Å**, while two Anthropic Cas9 designs (ranks 2 and 21) have zero target-side heavy-atom contacts within 5 Å (an empty target-side contact list, flagged in the annotation audit) and form two empty-residue singleton clusters (C56 and C58) among the 421 clusters. Across the 5,109 designs, **5,054** have models used for contact extraction (**1,309** Anthropic design models, **76** Anthropic predicted models and **3,669** Overath predicted models), and **55** use source-provided contact annotations. In the design-level structure-linked table, both the original extraction categories (981 design models and 459 predicted models for Anthropic) and the harmonized structure-map provenance categories (1,309 model-based design entries, 76 model-based predicted entries and 55 contact-only entries without a model for Anthropic; 3,669 model-based predicted entries for Overath) are explicitly preserved and reconciled in the accompanying data dictionary. The public Anthropic release lists predicted co-fold models for all 1,440 designs; for the 55 contact-only designs, we retained the provider’s archived target-side contact annotations (minimum atom distances all ≤5 Å) while recording a re-extraction audit: 54 of 55 match identically, and one Mythos Preview single-target Latent GDF-8 design (rank 17) yields 33 target residues upon re-extraction versus 32 archived (which would shift total clusters from 421 to 422 if substituted). For all **5,054** modeled designs (3,669 Overath and 1,385 Anthropic), the structure-linked table provides both target-side contact lists and binder-side contact fields (with binder-chain and target-chain identifiers); 25 backbone-only models (24 backbone and one backbone-threaded) have empty binder-side lists; the 25 raw Cα-trace models have non-empty lists. Supplementary re-extracted binder-side contacts for the 55 contact-only designs are archived separately. Because released Anthropic design models span full-atom, backbone-level, sequence-mapped and Cα-only representations, extracted contacts reflect the heavy atoms present in each source coordinate file.

Contacts were indexed by target sequence position rather than by model-specific residue numbers; chain numbering was normalized where needed. Pairwise Jaccard distances between target-side contact sets were calculated within each target group, and average-linkage clustering used a Jaccard distance cutoff of 0.5 (similarity 0.5). Clusters were numbered within target groups, giving 421 target-resolved clusters (419 non-empty plus two empty Cas9 singletons). All 5,109 designs, including those without labels, entered clustering. Interface features include relative solvent-accessible surface area (SASA), residue hydrophobicity, charge and aromatic fractions, local curvature, hull depth, Cα neighbor counts, pLDDT where available, and distance to the nearest N-glycosylation sequon. All interface annotations are model-derived. The 345 Overath records that match the full ProteinBase release are included in the structure-linked layer; they lie outside the primary set but are kept for structural analyses.

## Sequence overlap, fixed-ratio groups and analysis sets

The Overath article title names 3,766 experimentally characterized binders, but the distributed final table has 3,676 rows. Seven rows lack a sequence, leaving 3,669 with a sequence and structure. The source release does not explain the 90-row difference between the title count and the final table. We matched Overath to the full 4,280-design ProteinBase release and found 345 exact sequences (49 positive on the Overath side). Comparing binary outcomes across those 345 shared sequences in the Overath–ProteinBase label cross-tabulation reveals **15 label discordances** (11 coded negative in Overath / positive in ProteinBase; 4 coded positive in Overath / negative in ProteinBase), reflecting assay-threshold and replicate-aggregation differences between releases. Additional cross-source sequence overlaps documented in the nine-source overlap matrix include 127 sequences shared between ProteinBase and Anthropic scorpion-toxin binders and 14 between ProteinBase and BoltzGen-Adaptyv (representing distinct target assays or records retained under explicit provenance rules). The curated label layer keeps the 4,060 ProteinBase records and removes the 345 sequence-overlapping Overath records, while the structure-linked layer keeps all 3,669 Overath records. Of the 345 matches, 325 have a counterpart in the retained ProteinBase layer and 20 do not. The 20 unmatched copies are absent from the label layer but remain in the structure-linked layer. Sequence-level analyses use the 3,324 Overath records with no exact match to the full release; these include 345 positive labels. Ten Overath source groups have an observed exact 1:10 positive:negative ratio and contribute 2,706 records (246 positive; 2,706 of 3,669, 73.8%). The derived group table identifies these groups. None of these groups overlaps the 345 ProteinBase-matched Overath records, and all 2,706 are in the primary set. The 1:10 and overlap indicators are supplied as derived tables, not as additional columns in the curated record table.

For the interface-bin heterogeneity tests, we defined target groups by source, target and construct. Thirty-five target groups had source-supported interface clusters. Seventeen met the criteria of at least two interface bins and both binding-positive and binding-negative designs; Supplementary Table S2 lists their counts and eligibility. The smallest eligible group contained 30 designs. We kept all bins, including those with expected counts below 5, and used a permutation test instead of pooling sparse bins. Sixteen of the 19 Overath target groups contained one interface cluster, compared with none of the 16 Anthropic groups.

Many Overath groups derive from early epitope-focused campaigns (for example, the Cao et al. FGFR2 group) ^1,6^, whereas the Anthropic tasks sampled multiple target-surface regions; for that reason, most Overath groups cannot support within-target bin tests. We included only designs with a tested label; the five untested Latent GDF-8 records were excluded, leaving 55 designs in 31 bins for that group (3,746 designs and 330 bins total across the 17 eligible groups).

## Epitope-bin validation, residue hotspot enrichment and heterogeneity tests

The canonical permutation test used the Pearson chi-square statistic and 100,000 Monte Carlo label permutations within each of the 17 eligible target groups (excluding the 5 untested Latent GDF-8 designs), without stratification by task, alongside a task/campaign-stratified sensitivity analysis. The permutation *P* value is *P* = (*b* + 1) / (*B* + 1), where *b* is the number of permutation statistics at least as large as the observed statistic and *B* = 100,000. *q* values were adjusted by the exact ascending-rank Benjamini–Hochberg (BH) procedure across the 17 eligible target groups (and in a 16-group sensitivity analysis excluding 15-PGDH).

Residue-level interface hotspot and cold-region Fisher exact tests apply exact ascending-rank BH-FDR within each target group. In the residue-level hotspot analysis, 2,639 of 3,090 target positions with ≥2 contacts yielded finite Fisher exact P values; within-group BH-FDR identified 88 residues at q < 0.1, of which 72 met the ≥3-contact filter (52 hotspots and 20 cold regions; 13 hotspots and 18 cold regions in the Anthropic-only subset).Latent GDF-8 enters the residue-level hotspot analysis with its 60 structure-linked final labels, whereas the interface-bin heterogeneity analysis uses the 55 experimentally tested labels; excluding the five untested records leaves Latent GDF-8 with zero hotspots and zero cold regions, and the combined 52/20 totals are unchanged. The PD-L1 C2–C4 comparison was repeated within the Mythos Preview single-target task using a two-sided Fisher exact test; the pooled comparison across all tasks is reported for comparison only. Cluster definitions at Jaccard distance 0.50 (similarity 0.50) and 0.55 (similarity 0.45) were compared to assess sensitivity to the threshold; average linkage does not guarantee that every pair of members within a cluster exceeds the similarity threshold. For the 13 targets shared across tasks, we correlated target-level observed binding-positive fractions using Spearman rank correlation.

## Software and reproducibility

We extracted and harmonized structure contacts from the source complex coordinates; representative structural renderings use AlphaFold 3-architecture co-fold predictions computed with OpenFold3 weights (checkpoint of3-p2-155k; no AlphaFold 3 model parameters were used) ^14^. Data processing, statistical verification, MMseqs2 sequence clustering and figure generation used Python 3.12.9, NumPy 2.5.5, pandas 3.1.1, SciPy 1.18.1, Biopython 1.88, Matplotlib 3.11.2, scikit-learn 1.9.1, pyarrow 26.0.1 and Pillow 13.0.0 ^15^. All included analysis and figure-generation scripts use portable relative paths with no local machine path dependencies. The released final-stage script recomputes the 421 interface clusters, the 52/20 hotspot and cold-region calls, and the 47 mixed-scale pLDDT design flags from the released tables; the initial Anthropic-only contact script is retained for provenance, not as the final combined-layer pipeline. Raw structural models and upstream acquisition scripts remain at their source releases. Supplementary Note 1 and Supplementary Table S3 give the software, sequence-processing, overlap-provenance and reproducibility details.

## Data Records

Figure 1 summarizes the audited label and structure branches, a representative predicted interface, and target, cluster-size and sequence-length summaries. The atlas is distributed as standardized CSV/Parquet tables accompanied by a complete table-and-column data dictionary. The main curated record table (22,690 × 25) provides fields for source, target, binder sequence, binder length, binding label, label type, English-language experimental assay, expression host, audited and pre-audit entity types, entity reclassification reason, Twist CAR-T four-class call, functional and raw/accepted Kd fields, quality-control flags and record identifiers. The de-contaminated primary binary-label table (7,143 × 24) contains the 7,143 tested minibinder records in the primary binary binding set: 1,459 positive and 5,684 negative (20.43% positive; 6,429 unique sequences). Table 1 gives the exact label accounting, including the 2,194 non-minibinder final labels and the five untested Latent GDF-8 records outside the primary set.

**Figure 1.**
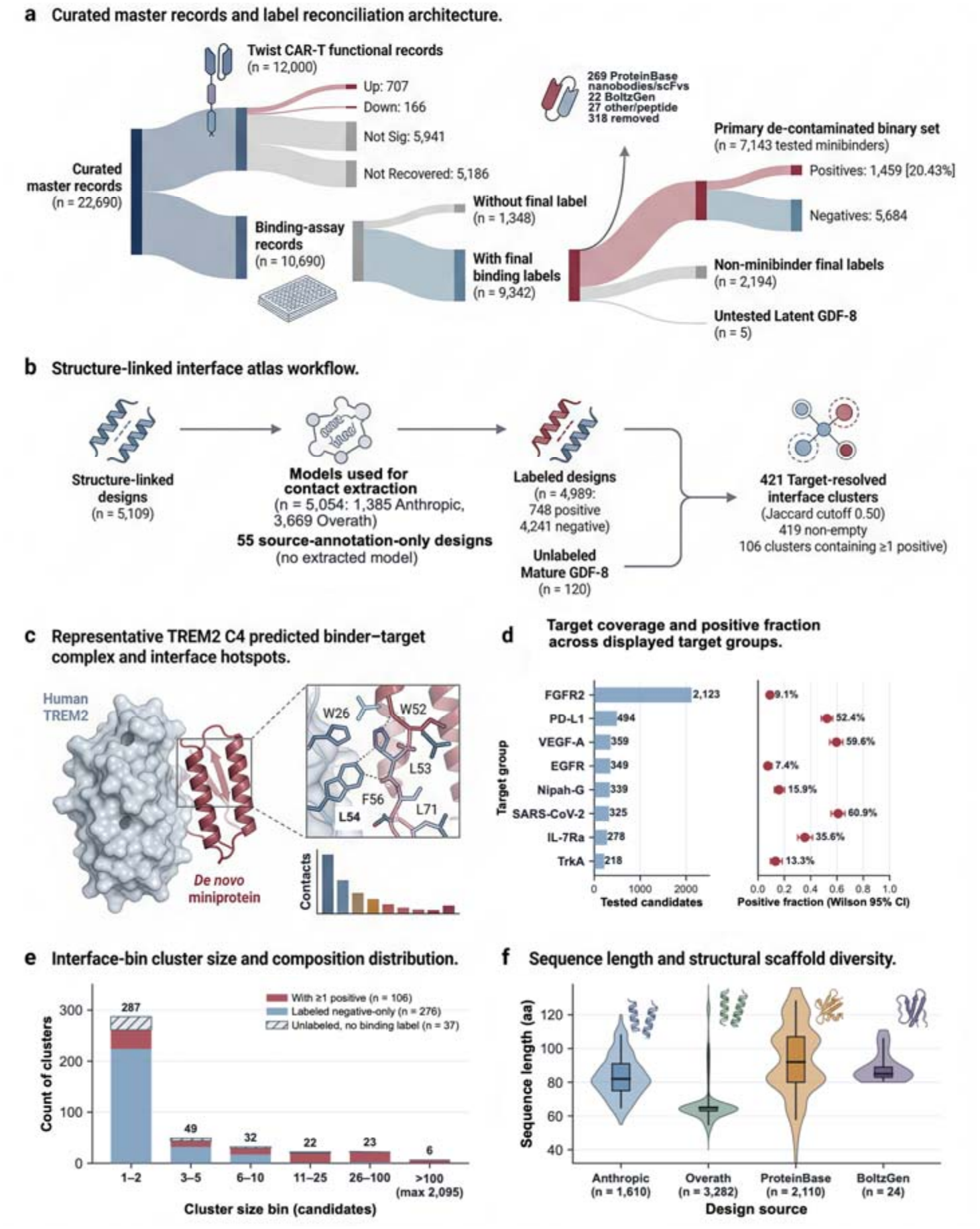
| Curated atlas architecture, label reconciliation, and target-resolved interface clusters. (**a**) Label reconciliation. The 22,690 curated records separate into 12,000 Twist CAR-T functional records and 10,690 binding-assay records. The de-contaminated primary binary set contains 7,143 tested minibinders (1,459 positive, 5,684 negative; 20.43% positive); quality-control filtering removed 318 records (269 ProteinBase-matched, 22 BoltzGen and 27 peptide/other). **(b) Structure-linked interface atlas workflow.** The 5,109 structure-linked designs yield 5,054 models used for contact extraction (1,385 Anthropic, 3,669 Overath) and 55 designs with source-provided contact annotations; 4,989 are labeled, and 120 Mature GDF-8 designs are unlabeled. The 421 target-resolved clusters (Jaccard 0.50) include 419 non-empty and 106 positive clusters. **(c) Representative TREM2 C4 predicted binder-target complex.** The adjacent contact bar chart is schematic. Residue numbers follow the 156-residue TREM2 construct used in the co-fold model and not full-length UniProt numbering. **(d) Target coverage and primary-set distribution.** Tested candidate count (left) and observed positive fraction with Wilson 95% confidence intervals (right) are shown for the eight displayed target groups. **(e) Interface-bin cluster size and composition.** The 419 non-empty clusters (plus two empty-contact Cas9 singletons, 421 total) are grouped into 1–2, 3–5, 6–10, 11–25, 26–100 and >100 member bins and split into three mutually exclusive states: ≥1 positive (106), labeled negative-only (276) and unlabeled (37). The 1–2 member bin contains 224 labeled negative-only and 26 unlabeled clusters; the largest cluster (2,095 members) is in the >100 bin. **(f) Sequence length and scaffold diversity.** Distributions (30–145 aa display window; Anthropic sources merged, combined range 55–174 aa, 1,610 of 1,612 in window) are shown for Anthropic, Overath, ProteinBase (n = 2,110) and BoltzGen-Adaptyv (n = 24; exact mapping, not merged into ProteinBase), with schematic scaffold icons. In total, 115 records lie outside 30–145 aa (33 ProteinBase <30, 38 ProteinBase >145, 42 Overath >145 and 2 Anthropic scorpion-toxin at 174 aa) and are excluded; the two Adaptyv EGFR R2 records (56 and 63 aa) remain in the 7,143 primary set but are not shown. All interfaces are model-derived.

**Table 1.** | Record and label accounting. Counts reconcile the curated record table to the de-contaminated primary binary-label set.

| **Layer** | **Records** |
|---|---|
| Curated records | 22,690 |
| Twist CAR-T functional records (excluded from binding denominator) | 12,000 (Up: 707; Down: 166; Not Sig: 5,941; Not Recovered: 5,186) |
| Binding-assay records (non-CAR-T) | 10,690 |
| Binding-assay records without a final binding label | 1,348 (1,327 untested; 21 tested without final label) |
| Records with final binding labels | 9,342 |
| Non-minibinder final labels (other, peptide, VHH, scFv) | 2,194 (1,471 other; 430 peptide; 268 VHH; 25 scFv) |
| Non-minibinder records in binding-assay layer (total) | 2,467 (2,194 labeled; 273 unlabeled) |
| Minibinder records with final labels | 7,148 |
| Primary binary labels (tested minibinders) | 7,143 (1,459 positive; 5,684 negative; 20.43% positive) |
| Minibinder final labels outside the primary set (untested Latent GDF-8) | 5 |

9,342 = 7,143 + 2,194 + 5. The 2,467 non-minibinder records in the binding-assay layer comprise 2,194 with a final binding label and 273 without one (including 230 reclassified Ig-fold/scFv records in the Adaptyv EGFR post-competition release and 41 reclassified ProteinBase-matched VHH/scFv records outside the primary set); only the final-label count enters the identity above. The 1,348 records without a final binding label comprise 1,327 records that were not tested and 21 tested records without a final label.

### Data field notes

Dissociation constants are retained as raw source values (in nM) and accepted positive-call values (in nM); negative binding labels have no accepted Kd, and target-level best-Kd summaries use accepted values only. Twist CAR-T functional outcomes (Up, Down, Not Sig, Not Recovered) are stored as a four-class functional label; the binary binding label is null for all CAR-T records. For 47 Latent GDF-8 designs with any target-side contact residue at source pLDDT <1, the mixed-scale mean pLDDT is null and the original value is retained as a raw mean pLDDT; a pLDDT scale flag distinguishes designs with all values on the 0–1 scale (20 designs) from those with mixed 0–1 and 0–100 scales (27 designs), and the number of contact residues below 1 per design is recorded. The flags and counts are propagated to the interface-cluster and residue-level hotspot tables. Two Cas9 designs with empty target-side contact sets but non-empty binder-side lists are flagged as having an empty target contact set with a present binder-side list; their binder-side lists are not evidence of a target interface.

The nine source releases and their contributions to the curated record table and the de-contaminated primary binary-label set are listed in Table 2. Source counts and label counts are different quantities. Twist contributed 12,000 functional CAR-T records and no primary-set binding labels; the Adaptyv post-competition release contributed 1,183 records without final binding labels (of which 242 were reclassified as VHH or scFv). Because ProteinBase absorbed shared miniproteins during source deduplication while excluding nanobodies and scFvs, entity-type reclassification review revealed that all 37 Adaptyv EGFR R1 records remaining outside ProteinBase were non-minibinders (35 VHH, 1 other, 1 peptide; leaving 0 primary minibinders), Adaptyv EGFR R2 retained 2 primary minibinders (2/2 positive; 72 removed from the pre-audit primary set and 93 records reclassified in the master), BoltzGen-Adaptyv retained 24 primary minibinders (23/24 positive; 190 removed from the pre-audit primary set and 198 records reclassified in the master), and Anthropic scorpion-toxin binders retained 297 primary minibinders (7/297 positive; 19 reclassified as ProteinBase other/peptide). ProteinBase and Overath share 345 exact sequences (49 positive on the Overath side) when Overath is compared with the full 4,280-design ProteinBase release. The curated label layer keeps the 4,060 ProteinBase records and removes the 345 sequence-overlapping Overath records; the structure-linked layer keeps all 3,669 Overath records. Of the 345 matches, 325 have a counterpart in the retained 4,060-record ProteinBase layer.

**Table 2.** | Records and primary-set labels by source. Curated records, reclassified non-minibinder counts, and de-contaminated primary-set binary binding labels are shown separately.

| **Source** | **Curated records** | **Reclassified in master** | **Primary-set labels** | **Positive** | **Negative** |
|---|---|---|---|---|---|
| Twist Bits to Binders CAR-T | 12,000 | 0 | 0 | 0 | 0 |
| ProteinBase | 4,060 | 2 | 2,181 | 728 | 1,453 |
| Overath 2025 meta-analysis | 3,324 | 0 | 3,324 | 345 | 2,979 |
| Anthropic Claude binder design | 1,440 | 0 | 1,315 | 354 | 961 |
| Adaptyv EGFR post-competition | 1,183 | 242 | 0 | 0 | 0 |
| Anthropic scorpion-toxin binders | 329 | 19 | 297 | 7 | 290 |
| BoltzGen-Adaptyv | 222 | 198 | 24 | 23 | 1 |
| Adaptyv EGFR R2 | 95 | 93 | 2 | 2 | 0 |
| Adaptyv EGFR R1 | 37 | 37 | 0 | 0 | 0 |
| **Total** | **22,690** | **591** | **7,143** | **1,459** | **5,684** |

The Twist records carry functional CAR-T labels (Up = 707, Down = 166, Not Sig = 5,941, Not Recovered = 5,186) but no binary binding labels. Adaptyv post-competition records have no final binding labels. Overath records in the curated layer exclude the 345 exact matches to the full ProteinBase release (49 positive); the structure-linked set uses all 3,669 Overath records (394 positive). The 345 removed Overath records and the 345 retained positive Overath records are different quantities. Full before/after counts by source are archived in the accompanying entity-type reclassification audit.

The structure-linked layer contains 5,109 designs: 1,440 from Anthropic Claude and 3,669 from Overath. Labels are available for 4,989 designs (1,320 Anthropic Claude and 3,669 Overath); 748 are positive (354 Anthropic Claude and 394 Overath). The 120 Mature GDF-8 records from Anthropic Claude without a final label are kept as unlabeled. Table 3 summarizes these denominators. The structure-linked table (5,109 × 43) provides target-side contact lists for all 5,109 designs (5,107 with ≥1 target-side contact within 5 Å; two Cas9 designs with 0 contacts), binder-side contact lists for all 5,054 modeled designs (3,669 Overath and 1,385 Anthropic), binder-chain and target-chain mappings, harmonized provenance annotations (contact status, contact source and annotation audit status), interface features and target-resolved interface cluster assignments.

**Table 3.** | Structure-linked designs and label coverage. Structural, contact and label denominators are reported separately; the structure-linked layer is not a subset of the primary set.

| **Source** | **Structure-linked** | **Models used** | **Contact-only** | **With ≥1 target contact** | **With binding label** | **Positive** |
|---|---|---|---|---|---|---|
| Anthropic Claude binder design | 1,440 | 1,385 | 55 | 1,438 | 1,320 | 354 |
| Overath 2025 meta-analysis | 3,669 | 3,669 | 0 | 3,669 | 3,669 | 394 |
| **Total** | **5,109** | **5,054** | **55** | **5,107** | **4,989** | **748** |

The 1,385 Anthropic models used for contact extraction comprise 1,309 design models and 76 predicted models. The 120 unlabeled records from Anthropic Claude are Mature GDF-8 designs without a final binding label. The 4,989 structure-linked labels include 350 records outside the primary set: 345 Overath records matching exact sequences in the full ProteinBase release (49 positive) and five untested Latent GDF-8 records with final labels. The 421 interface clusters were computed from the target-side contact sets of all 5,109 designs (419 non-empty clusters plus two empty Cas9 singletons); 106 clusters contain at least one positive. All interface annotations are model-derived.

The atlas is organized into core tables, quality-control tables, derived atlas tables, publication summary tables and portable figure scripts. Together these provide 22,690 curated records, 7,143 de-contaminated primary binary binding labels, 5,109 structure-linked designs (5,107 with ≥1 target-side contact; 5,054 modeled designs, of which 25 backbone-only models have empty binder-side lists), the design-to-structure mapping, 421 interface clusters, corrected BH-FDR residue-level hotspot summaries (52 hotspots, 20 cold regions), sampling-sensitivity and source-group summaries, and canonical permutation interface-bin heterogeneity results for 17 eligible target groups. Every column of every core table is documented in the accompanying data dictionary. A record-level sequence check reports canonical 20-amino-acid validity, length, entity class and primary-set membership for all 22,690 records.

Design-level and cluster-level tables provide interface contacts. The 5,054 models used for contact extraction are not redistributed with the atlas release; they remain available through the source releases ^5,6^. For 55 Anthropic designs, the structure-linked table provides source contact annotations only (no binder-side contact list); public predicted co-fold models exist, and supplementary re-extracted binder-side contacts plus the 55-design re-extraction comparison are provided in the accompanying release. All 55 source-provided annotations have minimum atom distances ≤5 Å, matching the contact cutoff.

The interface layer has 35 target groups with 421 clusters; the 17 eligible target groups for interface-bin heterogeneity are a subset of them (Supplementary Table S2). Target coverage varies by source and target and is summarized in the target-group table. The 421 clusters have a median of 2 members, and 187 are singletons. Target-cluster identifiers are unique only within a target group.

The atlas also provides derived tables for sequence overlap and sampling. Ten Overath source groups have an observed exact 1:10 positive:negative ratio, contributing 2,706 of the 3,669 Overath records (73.8%; 81.4% of the 3,324 Overath records in the primary set; FGFR2 alone contributes 2,123 records, 193 positive). The accompanying derived tables identify these groups, their contribution counts, and the five targets where exclusion leaves no complete non-sampled denominator. All 2,706 records are in the primary set, and none is among the 345 Overath sequences that match the full ProteinBase release; the 1:10 and exact-match indicators do not intersect. An Overath-to-ProteinBase matching table records overlap with the full release, including the 345 matched Overath sequences (49 positive) and the 325 matches present in the retained 4,060-record ProteinBase layer.

Source versions and access dates are listed in Supplementary Table S4. The release contents, with table descriptions, formats, row and column counts and primary keys, are listed in Supplementary Table S5.

## Technical Validation

### Label accounting and entity-type audit

The binding-label counts are consistent across Tables 1–3 and Figure 2e; the released source summary reports Twist functional labels separately from binding labels. The 22,690 curated records consist of 12,000 Twist CAR-T functional records (Up = 707, Down = 166, Not Sig = 5,941, Not Recovered = 5,186) and 10,690 binding-assay records. The binding-assay records consist of 9,342 records with final binding labels and 1,348 records without a final binding label. The 9,342 records with final binding labels consist of 7,143 labels in the de-contaminated primary binary-label set (1,459 positives, 5,684 negatives; 20.43% positive), 2,194 non-minibinder final labels (1,471 other, 430 peptide, 268 VHH/nanobody, 25 scFv) and five untested Latent GDF-8 labels (9,342 = 7,143 + 2,194 + 5). Removing the 318 non-minibinder conflicts from the pre-audit primary set eliminated all cross-cohort sequence clustering between de novo minibinder positives (n = 1,435 unique sequences ≥30 aa) and natural VHHs (0 mixed clusters across 80%, 50% and 30% MMseqs2 identity thresholds). The sequence-clustering comparison uses the 1,543 natural VHH sequences in the analysis table; adding the remaining 10 SAbDab2 sequences leaves 0 mixed clusters at all three thresholds; the 10-sequence sensitivity check is not included in the released analysis tables. Figure 2a summarizes the entity-type audit. The five untested Latent GDF-8 records differ from the 120 unlabeled Mature GDF-8 records: the former have a final label but were not tested, whereas the latter lack a final binding label. The atlas retains and flags both groups instead of forcing them into a binary class.

**Figure 2.**
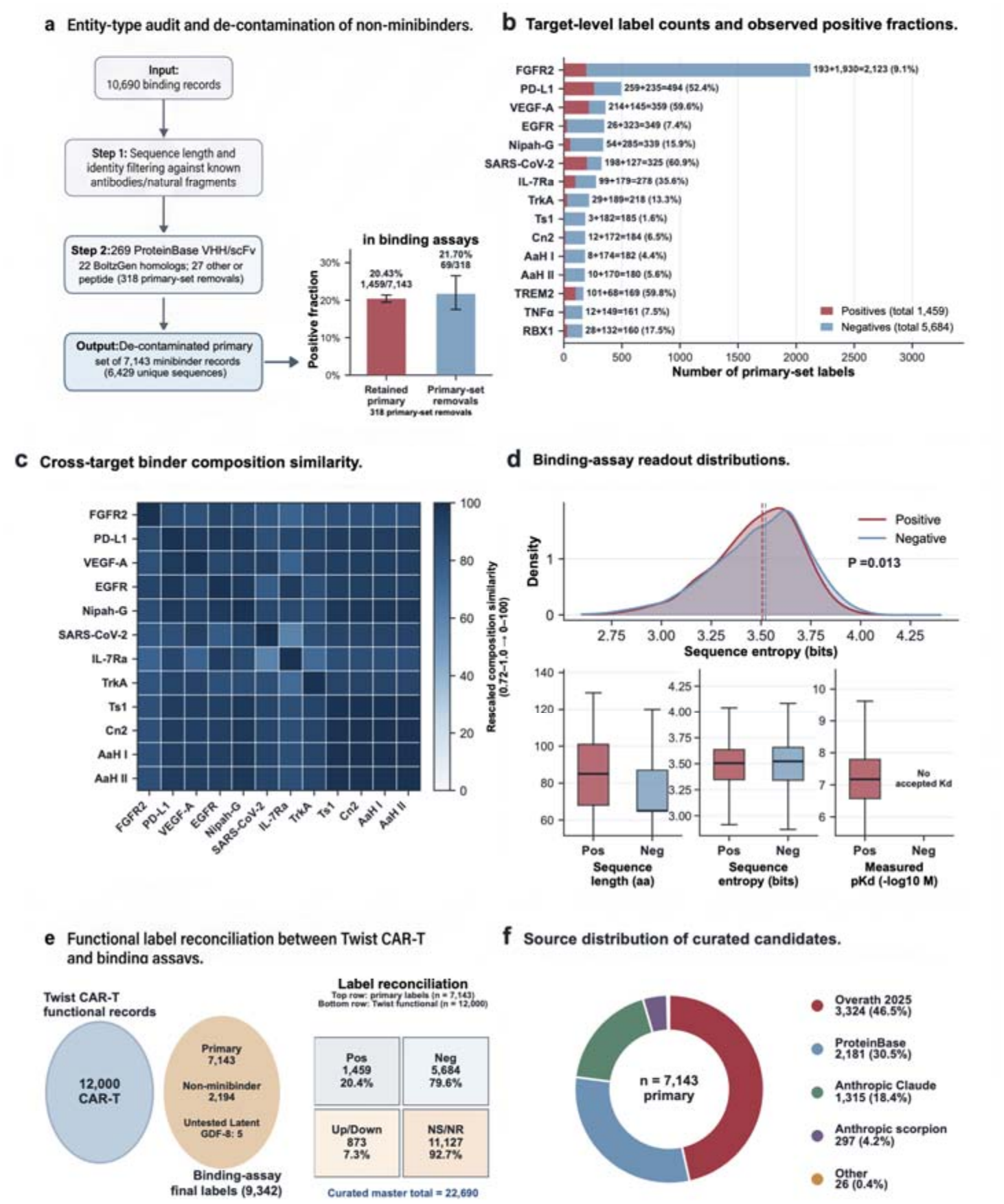
| Label reconciliation, entity de-contamination, and active target-level distribution. (**a**) Entity-type audit and reclassification. The 10,690 binding-assay records (all 20–250 aa) were screened for entity identity, and 269 ProteinBase nanobodies/scFvs, 22 BoltzGen homologous nanobodies and 27 peptides/other false minibinders (318 records) were identified. The de-contaminated primary set contains 7,143 true minibinder records (6,429 unique sequences). The 10,690 binding-assay records divide into 7,143 primary labels, 2,194 non-minibinder final labels, 1,348 records without a final binding label and five untested Latent GDF-8 records; the 318 removed records came from the pre-audit primary set of 7,461. The adjacent bar chart compares the primary-set positive fraction with Wilson 95% confidence intervals for the retained primary minibinders (1,459/7,143 = 20.43%) and the 318 primary-set removals (69/318 = 21.70%). (b) Target-level label splits. Horizontal stacked bars show the actual numbers of positives (burgundy) and negatives (blue) for the 15 displayed target groups; labels give positives+negatives=total n and the observed positive fraction. The totals are 1,459 positives and 5,684 negatives. (c) Cross-target composition similarity. The matrix summarizes amino-acid composition similarity for 12 target groups, including four scorpion-toxin targets. The color scale is the composition cosine similarity linearly rescaled so that 0.72 maps to 0 and 1.0 maps to 100; the raw pairwise values range from 0.89 to 1.0. (d) Binding-assay readout distributions. Sequence entropy is shown for positive and negative labels (two-sided Mann–Whitney *P* = 1.3 × 10□²). Box plots show sequence length restricted to the displayed 35–130-aa window (1,399 positive and 5,537 negative records of 1,459 and 5,684) and sequence entropy (all labels); the length test gives *P* = 2.3 × 10□□¹. The pKd box plot shows accepted positive-label pKd only; negative labels have no accepted Kd and are annotated as unavailable. (e) Functional-label reconciliation. Twist CAR-T functional records (12,000) and binding-assay final labels (9,342) are shown as disjoint layers. The binding-assay labels comprise 7,143 primary labels, 2,194 non-minibinder labels and five untested Latent GDF-8 labels. The primary set has 1,459 positive and 5,684 negative labels. The 2×2 summary table uses separate denominators: the primary positive/negative cells use 7,143 labels (1,459, 20.4%; 5,684, 79.6%), whereas the Twist Up/Down and Not Sig/Not Recovered cells use 12,000 functional records (873, 7.3%; 11,127, 92.7%). The curated master total is 22,690; the rows are not a cross-tabulation. (f) Source distribution. The 7,143 primary-set labels comprise Overath (3,324, 46.5%), ProteinBase (2,181, 30.5%), Anthropic Claude (1,315, 18.4%), Anthropic scorpion-toxin (297, 4.2%) and other (26, 0.4%). The other category contains BoltzGen (24) and Adaptyv R2 (2) records.

### Coverage across targets and source groups

Figure 2b shows de-contaminated primary-set label splits and observed binding-positive fractions for the displayed target groups. Six source groups contribute primary-set minibinder labels; their sizes and label counts are listed in Table 2, and Figure 2f shows the source distribution of the 7,143 primary-set labels. The three sources without primary-set minibinder labels (Twist functional, Adaptyv post-competition, and Adaptyv R1 after the VHH/scFv audit) are detailed in Table 2. Target coverage is uneven: a few targets contribute large structural groups, while many contribute small ones. The 35 interface target groups and the 17 eligible heterogeneity target groups are listed in Supplementary Table S2.

### Structure-linked interfaces

Across the 5,109 structure-linked designs, 5,054 use models for contact extraction and 55 use source-provided contacts (Figure 1b). Of these designs, 5,107 have at least one target-side heavy-atom contact within 5 Å (two Cas9 designs have zero), and 4,989 have binding labels. Representative predicted complexes for TREM2 C4 are shown in Figure 1c. Structural mappings of four representative interface clusters from TREM2, FGFR2 and PD-L1, including TREM2 C4, TREM2 C2 and PD-L1 C2, are shown in Figure 3d. Pairwise similarity among the 40 largest interface clusters and the corresponding hierarchical dendrogram are shown in Figure 3a and Figure 3c. The TREM2 group contains 90 designs, cluster C4 contains 49 designs, and eight residues reach contact frequency ≥0.70 (W26, L51, W52, L53, L54, F56, L57 and L71). The underlying target-side contact sets and cluster assignments are in the structure-linked design table and the interface-cluster table.

**Figure 3.**
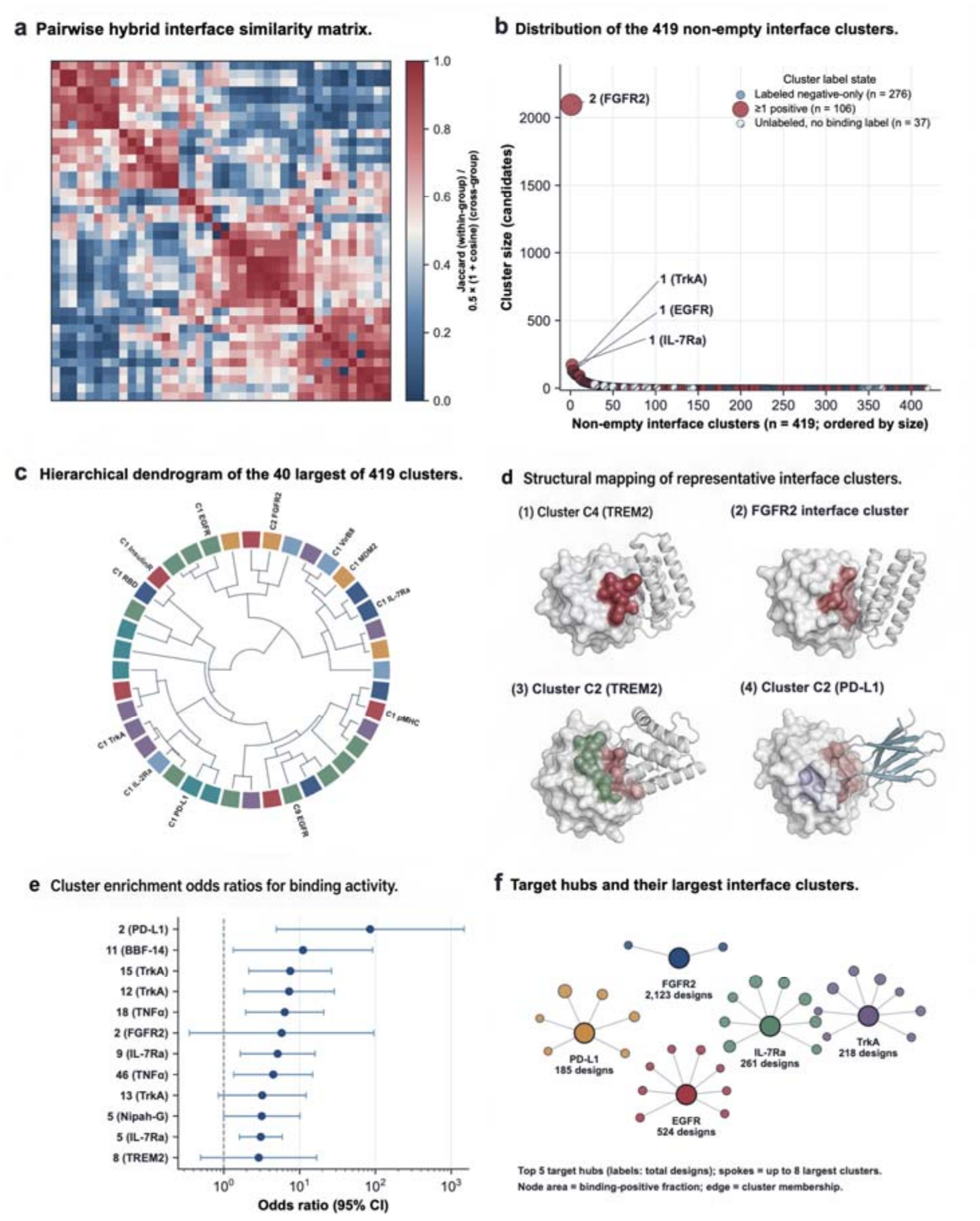
| Interface-bin Jaccard clustering and target-resolved interface clusters. (**a**) Pairwise hybrid interface similarity matrix. The 40 largest target-resolved interface clusters are ordered by average-linkage clustering. The color scale (0–1) uses target-side contact Jaccard similarity within a target group and 0.5 × (1 + cosine) of five cluster-level interface features, z-scored across the 40 displayed clusters, between target groups. Within-group cells use each cluster’s representative target-contact residue set; within-group pairs with empty contact-residue intersection are fixed at 0.0, with no feature-similarity fallback. **(b) Cluster-size distribution.** Sizes of the 419 non-empty clusters are ordered by member count. Color separates three mutually exclusive states consistent with Figure 1e: ≥1 positive (106 clusters), labeled negative-only (276) and unlabeled with no binding label (37; grey with hatching). The two empty-contact Cas9 singletons are excluded from this panel (421 target-resolved clusters in total). **(c) Hierarchical dendrogram.** The same 40 largest clusters are shown as a circular dendrogram; the 12 largest are labeled by cluster and target. The outer ring is colored by target group. **(d) Structural mappings.** Four representative interface clusters from TREM2, FGFR2 and PD-L1, including TREM2 C4, TREM2 C2 and PD-L1 C2, are mapped onto predicted structures. Cluster labels are shown for TREM2 C4, TREM2 C2 and PD-L1 C2; the FGFR2 interface has no assigned cluster identifier in the cluster table. **(e) Cluster-enrichment odds ratios.** Haldane-corrected odds ratios (0.5 added to each cell) with 95% Wald confidence intervals (log scale) are shown for the 12 clusters with the largest odds ratios among 59 clusters with at least 8 labeled designs. The dashed line marks an odds ratio of 1. **(f) Target-cluster network.** The five most represented target groups are shown with their largest interface clusters. Hub labels give the total structure-linked designs in each target group; spokes connect up to eight largest clusters per target. Node color identifies target groups, and node area reflects the cluster binding-positive fraction. All interfaces are model-derived.

These are model-derived interfaces, not experimental structures. Binder-side residue lists are populated for 5,029 of the 5,054 modeled designs; 25 backbone-only models (24 backbone and one backbone-threaded) have empty binder-side lists. For the 55 source-annotation-only designs, the binder-side residue list is empty in the structure-linked table while supplementary re-extracted binder-side contacts are archived in the accompanying release.

### Source overlap, label discordances and denominator independence

Matching Overath against the full 4,280-design ProteinBase release identifies 345 exact sequences, 49 positive on the Overath side (Supplementary Table S1; Figure 4c). Within these 345 shared sequences, 15 exhibit discordant binary calls between Overath and ProteinBase (11 Overath-negative/ProteinBase-positive; 4 Overath-positive/ProteinBase-negative; see the Overath–ProteinBase label cross-tabulation). Cross-source sequence overlaps across all nine sources are quantified in the nine-source overlap matrix (including 127 sequences shared between ProteinBase and Anthropic scorpion-toxin binders and 14 between ProteinBase and BoltzGen-Adaptyv). Treating the full 3,669 Overath structures as independent observations would double-count matching sequences. Sequence-level analyses therefore use the 3,324 Overath records with no exact match to the full release. The full 3,669/394 set remains available for structure and interface analyses, because the same sequence can represent distinct experimental records, targets and structures. Exact-sequence overlap does not account for shared backbones, campaigns or targets, so it does not measure independence.

**Figure 4.**
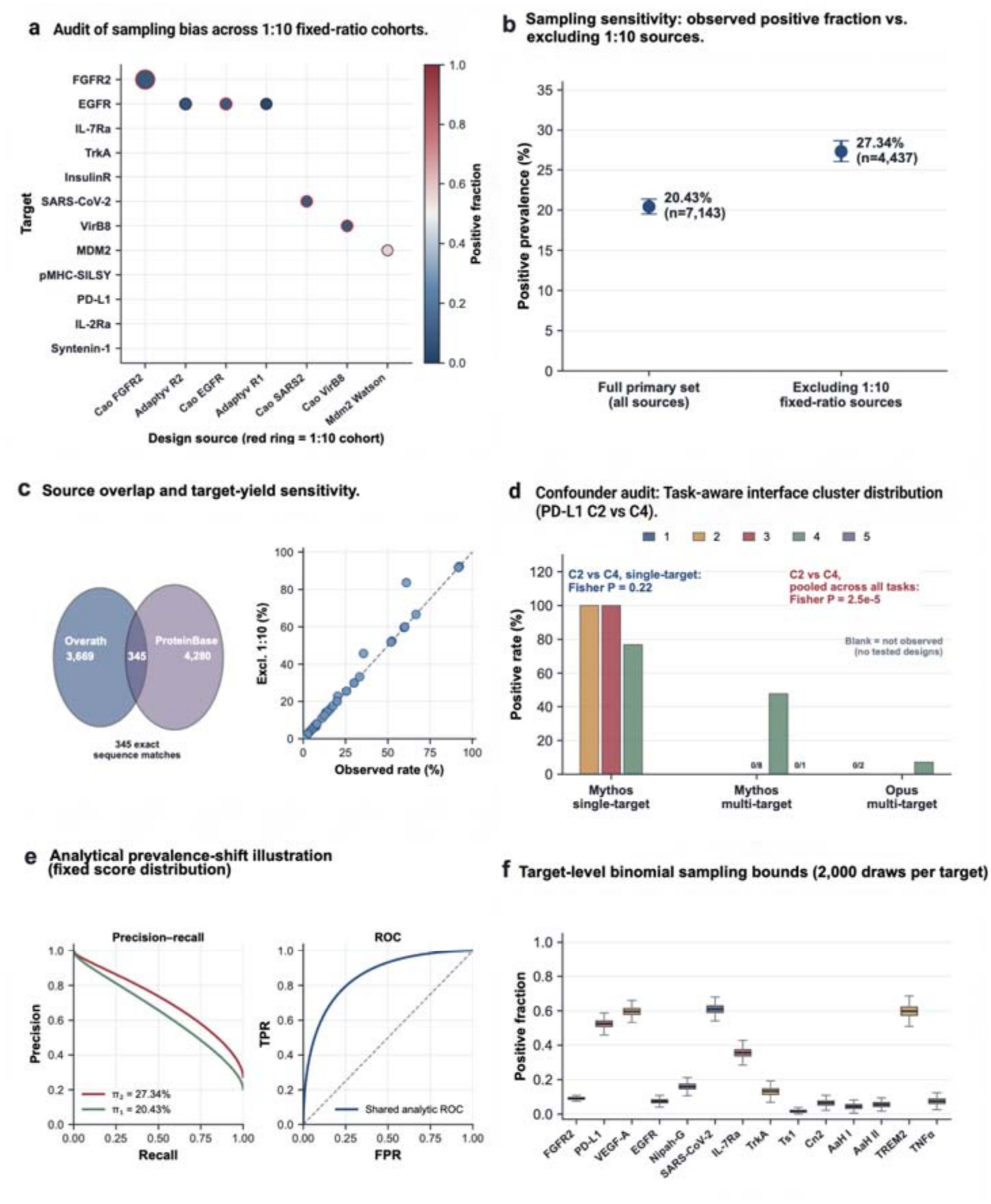
| Sampling sensitivity, fixed-ratio cohorts, and confounding audits. (**a**) Sampling-bias matrix. The target-by-source matrix shows the 12 most represented targets and seven design sources. Bubble area scales with record count, color gives the observed positive fraction, and red rings mark 1:10 fixed-ratio cohorts. **(b) Sampling sensitivity.** Positive prevalence is 20.43% in the full primary set (n = 7,143) and 27.34% after excluding the 1:10 fixed-ratio sources (n = 4,437). Error bars are Wilson 95% confidence intervals. **(c) Source overlap and target-yield sensitivity.** The Venn diagram shows 3,669 labeled Overath designs and the 4,280-design ProteinBase release, with 345 exact sequence matches. The scatter plot shows target-level observed positive rates against rates after excluding 1:10 sources (dashed diagonal). **(d) Task-aware confounder audit.** PD-L1 interface clusters C1–C5 are shown across the three design tasks; blank cells indicate clusters not observed in that task, not an observed 0% positive fraction. C1 (0/2) is observed only in Opus 4.8 multi-target, C2 only in the Mythos Preview single-target task, C3 in both Mythos tasks, C4 in all three tasks and C5 (0/1) only in the Mythos Preview multi-target task. Within the Mythos Preview single-target task, C2 is 12/12 and C4 is 10/13 positive (Fisher *P* = 0.22). Pooling across all tasks gives *P* = 2.5 × 10 for C2 versus C4, but the comparison is task-confounded. **(e) Analytical prevalence-shift illustration (fixed score distribution).** A single Gaussian class-conditional score model (d′ = 1.5) produces one shared ROC curve and two analytic precision-recall curves at prevalence π = 20.43% and π = 27.34%; changing prevalence shifts precision-recall but not ROC. **(f) Binomial sensitivity bounds.** Box plots show 2,000 independent binomial draws of target-level positive counts at the observed n and positive fraction for the 14 most represented target groups (parametric simulation, not bootstrap resampling).

### Sampling sensitivity

Ten Overath source groups have an observed exact 1:10 positive:negative ratio. They account for 2,706 of the 3,669 Overath records, dominated by FGFR2 (2,123 records, 193 positive), and include 246 positive records. Excluding these groups changes the de-contaminated primary-set denominator from 7,143 to 4,437 and positives from 1,459 to 1,213, shifting the observed binding-positive fraction from 20.43% to 27.34% (Figure 4b; excluding FGFR2 alone shifts the denominator to 5,020 and positives to 1,266, or 25.22%). For five targets (FGFR2, IL-2Ra, IL-10Ra, LTK and VirB8), all records are from fixed-ratio groups, so exclusion removes the target entirely. Five other targets lose only part of their records. The atlas therefore flags these groups and does not treat the 1:10 ratio as natural prevalence. These records account for 2,706/3,669 (73.8%) of the full Overath structure layer and 2,706/3,324 (81.4%) of the Overath records in the primary set. Figure 4a shows the target– and source-resolved sampling-bias audit.

### Task-aware interface example

Contact-defined interface clusters are not equally informative across tasks. Figure 4d shows PD-L1 clusters C1–C5 across three design tasks. Cluster C2 appears only in the Mythos Preview single-target task: its 12 designs are all positive (12/12), whereas cluster C4 in the same task is 10/13 positive (two-sided Fisher *P* = 0.22). Pooling across tasks yields an artificially small P = 2.5 × 10 for C2 versus C4 because C2 has no designs in the other two tasks; restricting the test to the single task that sampled both clusters removes this compositional confounder. At a Jaccard distance of 0.55 (similarity 0.45), clusters C2, C3 and C4 merge into one 87-design cluster (39/87 positive), so the boundary is sensitive to the threshold. By contrast, TREM2 cluster C4 is observed in all three tasks (14/17, 18/20 and 11/12), so it can be compared within each task. Target-level observed binding-positive fractions are correlated across tasks (Spearman _ρ =_ 0.48, 0.70 and 0.88 across the three task pairs); task-specific differences remain.

### Interface-bin heterogeneity

Across the 17 eligible target groups (3,746 tested designs in 330 interface bins: 618 positive, 3,128 negative; excluding the five untested Latent GDF-8 records so that Latent GDF-8 contains 55 designs in 31 bins), we tested binding-outcome heterogeneity across interface bins using 100,000 Monte Carlo label permutations with exact Benjamini–Hochberg correction. Three target groups reached *q* < 0.05: Overath EGFR (*q* = 0.00034), Anthropic PD-L1 (*q* = 0.000425) and Anthropic TREM2 (*q* = 0.0322) (Figure 5c). Anthropic Latent GDF-8 did not reach significance (*q* = 0.0933). A 16-group sensitivity analysis excluding 15-PGDH, the only eligible group with a single positive design, left the exact same three groups significant (Overath EGFR, *q* = 0.00032; Anthropic PD-L1, *q* = 0.00040; Anthropic TREM2, *q* = 0.0303; Latent GDF-8, *q* = 0.0878). PD-L1 remains task-confounded; a task/campaign-stratified permutation sensitivity analysis further confirms that within-task evidence for PD-L1 weakens once task confounding is controlled. The remaining 14 target groups showed no evidence of heterogeneity after correction, although sparse bins and limited sample sizes constrain statistical power (minimum detectable effects at 80% power are reported in the accompanying heterogeneity summary). Eligibility required at least two interface bins and both binding outcomes; all bins were retained, and sparse bins were evaluated by permutation.

**Figure 5.**
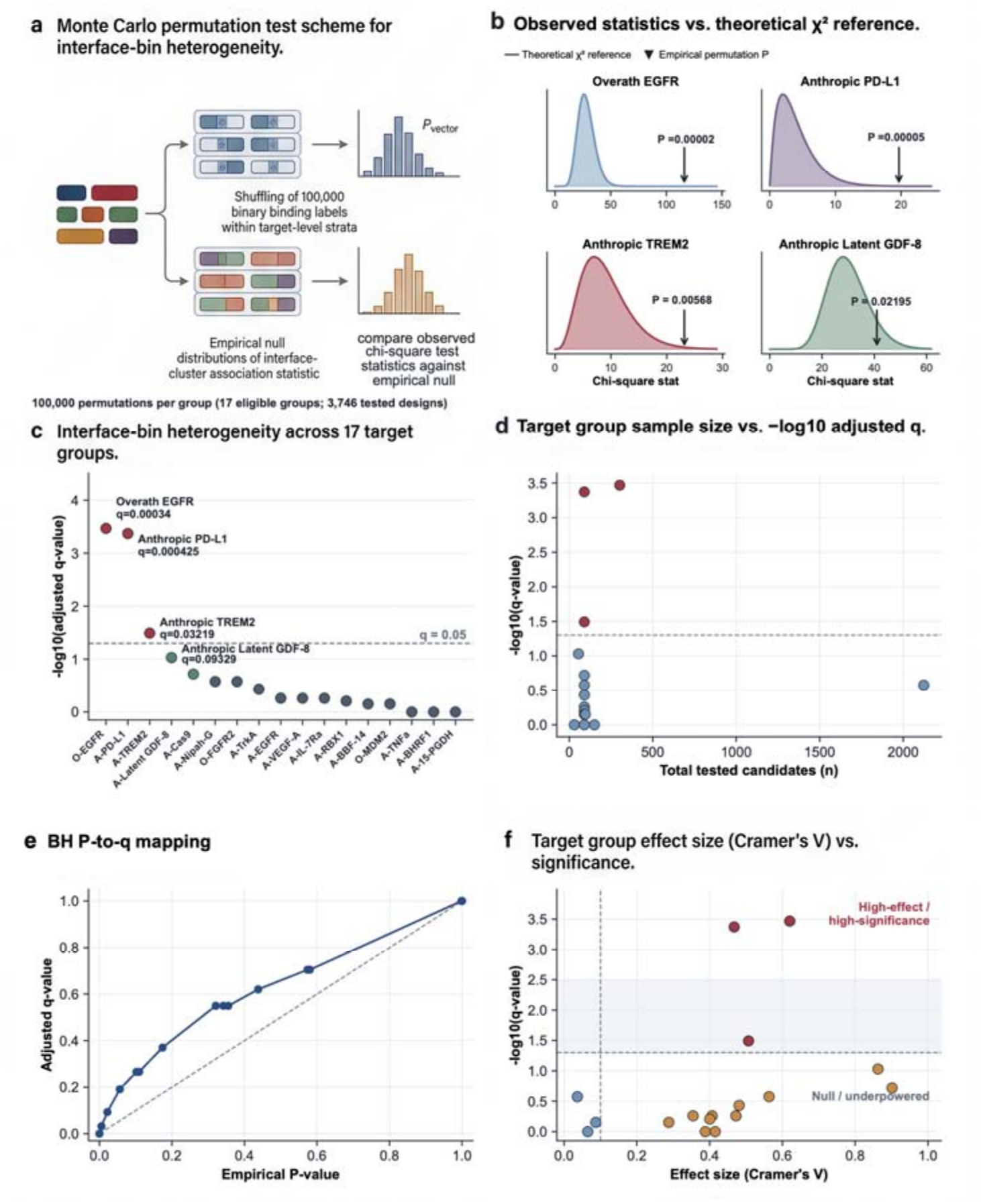
| Statistical and Monte Carlo permutation significance testing across target groups. (**a**) Permutation scheme. A total of 100,000 permutations per group (17 eligible groups; 3,746 tested designs) shuffle binary binding labels within target-level strata, and observed Pearson chi-square statistics are compared with empirical null distributions. **(b) Null and observed statistics.** Observed chi-square statistics (arrows) are shown against theoretical χ² reference curves for the four target groups with the smallest empirical permutation P values. These groups are Overath EGFR (*P* = 2 × 10□□), Anthropic PD-L1 (*P* = 5 × 10□□), Anthropic TREM2 (*P* = 0.00568) and Anthropic Latent GDF-8 (*P* = 0.02195); the P values shown are empirical permutation P values. **(c) Interface-bin heterogeneity.** −log□□ Benjamini– Hochberg-adjusted *q* values are shown for the 17 eligible target groups. These groups contain 3,746 tested designs in 330 interface bins; the five untested Latent GDF-8 records were excluded, leaving 55 designs in 31 bins for Latent GDF-8. Group labels use A for Anthropic and O for Overath. The dashed line marks *q* = 0.05. Overath EGFR (*q* = 0.00034), Anthropic PD-L1 (*q* = 0.000425), Anthropic TREM2 (*q* = 0.0322) and Anthropic Latent GDF-8 (*q* = 0.0933) are labeled, and the first three reach *q* < 0.05. **(d) Sample size and significance.** Total tested candidates are plotted against −log□□ *q* for the 17 groups. The dashed line marks *q* = 0.05; only the 17 observed target-group values are shown, with no fitted trend. **(e) BH P-to-q mapping.** Benjamini–Hochberg-adjusted *q* values are plotted against empirical permutation *P* values for the 17 groups. The dashed diagonal marks equality. **(f) Effect size and significance.** Cramér’s V is plotted against −log□□ *q* for the 17 groups. Dashed lines mark Cramér’s V = 0.10 and *q* = 0.05, and panel labels mark the high-effect/high-significance and null/underpowered regions.

## Usage Notes

### Binding-positive fractions reflect the sampled records, not intrinsic designability

Public releases do not contain the complete set of designs that a laboratory could have made. Source inclusion, assay choice (biophysical SPR/BLI versus YSD/FACS enrichment), molecular entity class, target construct and sampling all affect observed fractions. The ten Overath source groups with a 1:10 positive:negative ratio are a clear case: they contain 2,706 of 3,669 Overath records and 246 of 394 Overath positives, so treating them as natural prevalence would dominate the denominator. Every fraction should be reported with its denominator, source composition and group indicators. Absolute rankings reflect the sampled records, not intrinsic target difficulty. Overath et al. report in their Methods that some source campaigns were randomly downsampled to a tenfold excess of non-binders; the 1:10 ratio therefore reflects that sampling design, not natural prevalence ^6^.

### Layers have different denominators

The 22,690 curated records, 9,342 records with final binding labels, 7,143 de-contaminated primary-set labels, 5,109 structure-linked designs, 5,107 designs with ≥1 target-side contact, 4,989 structure-linked labels, 748 structure-linked positives and 421 interface clusters are distinct quantities. A source-label binding fraction uses the 4,989 designs with final labels (or 4,984 after excluding the five untested Latent GDF-8 records, and 4,639 after further excluding the 345 Overath–ProteinBase exact matches), rather than all 5,109 structure-linked designs. The structure-linked labels include 350 records outside the primary set, so they are not a subset of it. Likewise, record-level counts differ from sequence-deduplicated counts: across all lengths, the 7,143 primary-set records correspond to 6,429 unique sequences (1,438 positive and 5,064 negative, with 73 sequences appearing with both labels across targets or sources). The atlas retains one row per reported record; the same sequence can appear against multiple targets, in multiple sources, and with different labels. Unique-sequence analyses require an explicit deduplication rule and a report of the overlap.

### CAR-T functional labels and binding labels should not be pooled

Twist CAR-T records report a functional proliferation-enrichment outcome under a distinct cell-based assay and construct context. All 12,000 records are stored as a four-class functional label (Up = 707, Down = 166, Not Sig = 5,941, Not Recovered = 5,186), with the binary binding label set to null and depleted (Down) constructs marked as depleted-down in the quality-control fields. They are retained as a separate layer and excluded from binding denominators, just as Adaptyv post-competition records lacking final binding labels are excluded from the primary set while remaining inspectable in the curated record table.

### Exact-sequence overlaps and label discordances need an explicit rule

The 345 full-release Overath–ProteinBase exact matches (including 15 binary label discordances) are a property of the public data. For sequence-independent analyses, use the 3,324 Overath records with no exact match to the full release. For structure and experimental-replication analyses, use the 3,669/394 structure-linked layer, which includes the 345 matching records. The choice should be reported. Exact-sequence matching ignores shared backbones, target panels and campaign structure. It is a conservative identifier check, not a proof of independence.

### Task-aware interface comparisons

PD-L1 cluster C2 is present only in one task; the apparent C2–C4 contrast is task-confounded. TREM2 C4 is the stronger cross-task example. Any use of cluster-level binding-positive fractions should stratify by task, report missing bins, and check cluster-definition sensitivity. Clustering at a Jaccard distance of 0.55 (similarity 0.45) merges PD-L1 C2, C3 and C4, so conclusions should not depend on a single Jaccard distance. Average-linkage clusters are defined by the linkage level, not by pairwise similarity of every member.

### Structure and interface limits

All interfaces are predicted. Source releases differ in structure-generation method, confidence reporting, and chain conventions; the atlas harmonizes chain and residue mapping without turning predicted models into experimental structures. The contact definition (5 Å heavy-atom distance) and clustering cutoff (Jaccard distance 0.50) are analysis choices, and alternate thresholds will change cluster membership. Target-side annotations cover 5,107 of 5,109 designs with at least one contact (two Cas9 designs have zero heavy-atom contacts within 5 Å). Binder-side fields are populated across the 5,054 modeled designs except for 25 backbone-only models (24 backbone and one backbone-threaded), and remain empty in the structure-linked table for the 55 source-annotation-only designs (whose supplementary re-extracted binder contacts and the 1-residue Latent GDF-8 rank-17 audit difference are archived in the accompanying release). Mean pLDDT remains incomplete where source releases did not report it. Because released design models vary in side-chain atom completeness (full-atom versus backbone or Cα coordinates), an absent heavy-atom contact is not evidence of no physical contact. Finally, all 421 clusters include every structure-linked design regardless of label status rather than positive hits alone.

## Data Availability

The standardized atlas, audited core and derived tables, complete data dictionary, figure source-data tables and SHA-256 checksum manifests form the accompanying version 1.1.0 data release, which is deposited in Zenodo (https://doi.org/10.5281/zenodo.25555174). The source releases are Anthropic Claude (5), Overath et al. including its Zenodo dataset (6), Adaptyv ProteinBase (7), Adaptyv EGFR competitions (8), Twist Bits to Binders (9), Anthropic scorpion toxin (10) and BoltzGen (13). The 5,054 models used for contact extraction remain at the original Anthropic and Overath releases ^5,6^. The public Anthropic release lists predicted co-fold models for all 1,440 designs; for 55 designs, we retained the source-provided contact annotations. The atlas supplies the mappings, contacts, interfaces and cluster assignments needed to reproduce all analyses. The 345 Overath–ProteinBase overlaps are flagged using the full 4,280-design ProteinBase release; the curated label layer retains 4,060 ProteinBase records, of which 325 match an Overath sequence in the full 3,669-record structure-linked layer.

## Code Availability

All portable analysis, integrity-verification and figure-generation code is provided in the accompanying code release under the MIT license, with pinned software dependencies. Supplementary Note 1 describes the analysis workflow, software environment and code organization. The code repository is publicly available on GitHub at https://github.com/biofade/binder-atlas, and the version 1.1.0 release is archived on Zenodo at https://doi.org/10.5281/zenodo.25555174.

## Author Contributions

L.Y., Y.F. and Z.W. contributed equally to conceptualization, data curation, formal analysis, investigation, methodology, visualization, and writing (original draft and revisions). X.G. and Y.L. supervised the study, contributed to conceptualization and methodology, and reviewed and edited the manuscript. All authors read and approved the final manuscript.

## Acknowledgements

The authors thank the creators of the public binder-design releases and the developers of the open-source analysis and visualization tools used in this work.

## References

1. Cao, L. et al. Design of protein-binding proteins from the target structure alone. Nature 605, 551–560 (2022).

2. Watson, J. L. et al. De novo design of protein structure and function with RFdiffusion. Nature 620, 1089–1100 (2023).

3. Dauparas, J. et al. Robust deep learning-based protein sequence design using ProteinMPNN. Science 378, 49–56 (2022).

4. Pacesa, M. et al. One-shot design of functional protein binders with BindCraft. Nature 646, 483–492 (2025).

5. Anthropic. Claude protein binder design data release. Hugging Face Datasets https://huggingface.co/datasets/Anthropic/claude-protein-binder-design (2026).

6. Overath, M. D. et al. Predicting experimental success in de novo binder design: a meta-analysis of 3,766 experimentally characterised binders. bioRxiv https://doi.org/10.1101/2025.08.14.670059 (2025); dataset 10.5281/zenodo.15722219.

7. Adaptyv Bio. ProteinBase: experimentally tested protein designs from Adaptyv Bio. Hugging Face Datasets https://huggingface.co/datasets/adaptyvbio/proteinbase (2026).

8. Adaptyv Bio. Adaptyv Bio EGFR binder competition datasets (R1, R2 and post-competition release). GitHub https://github.com/adaptyvbio/egfr_competition_1, https://github.com/adaptyvbio/egfr_competition_2 and https://github.com/adaptyvbio/egfr2024_post_competition (2025).

9. Kosonocky, C. W. et al. Validation and analysis of 12,000 AI-driven CAR-T designs in the Bits to Binders competition. Mol. Syst. Biol. 22, 1688–1712 (2026); data 10.5281/zenodo.20451404.

10. Anthropic. Scorpion-toxin binder design data release. Hugging Face Datasets https://huggingface.co/datasets/Anthropic/scorpion-toxin-binder-design (2026).

11. Garcia, M., Dixit, S. M. & Rocklin, G. J. Evaluating zero-shot prediction of monomeric protein design success by AlphaFold, ESMFold, and ProteinMPNN. Protein Sci. 35, e70453 (2026).

12. Chungyoun, M. & Gray, J. J. FLAb2: Benchmarking reveals that protein AI models cannot yet consistently predict developability properties. Patterns 7, 101713 (2026).

13. BoltzGen. Adaptyv benchmark data. Hugging Face Datasets https://huggingface.co/datasets/boltzgen/adaptyv_data1 (2025).

14. Abramson, J. et al. Accurate structure prediction of biomolecular interactions with AlphaFold 3. Nature 630, 493–500 (2024).

15. Cock, P. J. A. et al. Biopython: freely available Python tools for computational molecular biology and bioinformatics. Bioinformatics 25, 1422–1423 (2009).

