## Supplementary Information for "A curated atlas of protein binder candidates, assay labels and predicted interfaces"

22 December 2026 (version 1.1.0)

**Contents**

• Supplementary Note 1. Data version, reconciliation, eligibility and analysis workflow

• Supplementary Table S1 | Label, entity, overlap and structure-layer reconciliation

• Supplementary Table S2 | Interface-bin target-group counts and eligibility

• Supplementary Table S3 | Analysis workflow for the curated atlas

• Supplementary Table S4 | Public source datasets, versions, access dates and URLs

• Supplementary Table S5 | Release core file manifest and contents

**Supplementary Note 1. Data version, reconciliation, eligibility and analysis workflow**

This note describes the version 1.1.0 release, the entity-type and CAR-T label audits, the reconciliation of the label and structure layers, the interface-bin eligibility rule and the portable analysis workflow. The tables reproduce the record counts, label hierarchy, entity de-contamination counts, overlap counts, corrected residue-level hotspot enrichment, interface-cluster membership and figure source values described in the main text. The 5,054 models used for contact extraction are not redistributed; they remain at the Anthropic and Overath releases. Predicted co-fold models are publicly available for all 1,440 Anthropic designs; the 55 contact-only designs use source-provided contact annotations in the structure-linked table, with supplementary re-extracted binder-side contacts and the 55-design re-extraction audit archived in the accompanying release. Binder-side contact fields are present in the structure-linked table for all 5,054 modeled designs (3,669 Overath and 1,385 Anthropic); the lists are empty for 25 backbone-only models.

Source data were frozen on 15 December 2026; the audited and harmonized analysis and code bundle (version 1.1.0) was finalized on 22 December 2026. It contains the standardized curated and structure-linked record tables, derived analysis tables, portable relative-path analysis and figure-generation code, complete data dictionaries, and a SHA-256 checksum manifest; third-party raw source tables and structural coordinates remain at their original repositories under their original licenses. All verification analyses and figures were executed in Python 3.12.9 with NumPy 2.5.5, pandas 3.1.1, SciPy 1.18.1, Biopython 1.88, Matplotlib 3.11.2, scikit-learn 1.9.1, pyarrow 26.0.1 and Pillow 13.0.0 (pinned versions), plus MMseqs2 for sequence clustering. Structure contacts were extracted from the source complex coordinates; representative structural renderings use AlphaFold 3-architecture co-fold predictions computed with OpenFold3 weights (checkpoint of3-p2-155k; no AlphaFold 3 model parameters were used). Figure source data are provided with the release.

pLDDT quality control: 47 Latent GDF-8 structure-linked designs contain at least one target-side contact residue with source pLDDT <1 (20 with all pLDDT values on the 0–1 scale and 27 with mixed 0–1 and 0–100 scales). For these designs the mixed-scale mean pLDDT is null in the structure-linked table; the original mean pLDDT, the pLDDT scale flag and the number of contact residues below 1 are retained, and the flags and counts are propagated to the interface-cluster and residue-level hotspot tables.

**Label, entity-audit, overlap and version reconciliation**

**Supplementary Table S1 | Label, structure and overlap reconciliation.** Counts were recomputed from the audited curated record table, the de-contaminated primary binary-label table, the structure-linked table, the design-to-structure mapping and the upstream releases. These counts underlie Main Text Tables 1–3.

| **Item** | **Count** | **Basis or note** |
| --- | --- | --- |
| Curated records | 22,690 | Nine sources; 52 targets; all assay and metadata fields standardized to English |
| Twist CAR-T functional records | 12,000 | Excluded from binding denominators; stored as a four-class functional label (Up = 707, Down = 166, Not Sig = 5,941, Not Recovered = 5,186), with the binary binding label set to null and depleted (Down) constructs flagged as depleted-down. |
| Binding-assay records | 10,690 | Non-CAR-T |
| Binding-assay records with final binding labels | 9,342 | 7,143 primary minibinders + 2,194 non-minibinder final labels + 5 untested Latent GDF-8 |
| Binding-assay records without a final binding label | 1,348 | 1,327 not tested; 21 tested without a final label |
| Non-minibinder records (binding-assay layer) | 2,467 | 2,194 with final label (1,471 other, 430 peptide, 268 VHH, 25 scFv) + 273 without final label |
| Minibinder records with final labels | 7,148 | 7,143 in the primary set plus 5 untested Latent GDF-8 outside it |
| Primary binary labels (tested minibinders) | 7,143 | 1,459 positive; 5,684 negative (20.43% positive); 6,429 unique sequences (1,438 positive, 5,064 negative) |
| Primary binary unique sequences (≥ 30 aa) | 6,401 | 1,435 unique positive; 5,036 unique negative (70 sequences appear in both classes across targets/sources); 0 mixed clusters with natural VHHs |
| Reclassified records removed from pre-audit primary set | 318 | 269 ProteinBase nanobody/scFv records (244 VHH, 25 scFv) + 22 BoltzGen homologous nanobody records + 27 ProteinBase other/peptide records (22 other, 5 peptide) |
| Total entity reclassifications in the curated record table | 591 | 318 from the pre-audit primary set + 41 ProteinBase VHH/scFv records outside the primary set + 230 Adaptyv post-competition Ig-fold/scFv records + 2 ProteinBase VHH-design records (other → VHH) |
| Latent GDF-8 final labels outside the primary set | 5 | Final negative labels; not tested |
| Structure-linked designs | 5,109 | 1,440 Anthropic + 3,669 Overath (5,107 with ≥1 target contact; 2 Cas9 designs have 0 within 5 Å) |
| Models used for contact extraction | 5,054 | 1,309 Anthropic design models + 76 Anthropic predicted models + 3,669 Overath; all 5,054 have binder-side contact fields, including 25 backbone-only models whose binder-side list is empty |
| Source-contact-only designs | 55 | Anthropic; source-provided contacts (1 Latent GDF-8 design, rank 17, differs: 32 archived vs 33 re-extracted) |
| Structure-linked designs with a binding label | 4,989 | 1,320 Anthropic + 3,669 Overath |
| Structure-linked positives | 748 | 354 Anthropic + 394 Overath |
| Structure-linked labels outside the primary set | 350 | 345 Overath matches + 5 untested Latent GDF-8 |
| Target-resolved interface clusters | 421 | Computed from all 5,109 designs (419 non-empty + 2 empty Cas9 singletons); 106 contain ≥1 positive |
| Residue-level significant interface features (exact BH-FDR) | 72 | 52 designable hotspots + 20 cold regions across 3,090 combined residues (residue-level hotspot table; funnel: 3,090 positions with ≥2 contacts → 2,639 testable with finite Fisher P → 88 with q < 0.1 → at least 3 contacts filter → 52 hotspots + 20 cold regions); Anthropic-only subset: 13 hotspots + 18 cold regions |
| Overath final-release data rows | 3,676 | 3,669 with sequence and structure; 7 without sequence |
| Overath labels and structures | 3,669 | 394 positive; 3,275 negative |
| ProteinBase full release designs | 4,280 | Used for exact-sequence overlap comparison |
| ProteinBase records retained in the curated record table | 4,060 | 3,511 unique sequences; 769 of the 4,280 full-release designs are not represented (677 nanobody/scFv/Affibody designs excluded from the minibinder layer and 92 additional designs not retained at the target-record level) |
| Overath–ProteinBase exact matches | 345 | 49 positive on the Overath side; 15 label discordances (11 with Overath 0 and ProteinBase 1; 4 with Overath 1 and ProteinBase 0) |
| Matches represented in retained ProteinBase layer | 325 | 46 positive; 20 matched ProteinBase designs are absent from the retained layer |
| Overath records with no exact full-release match | 3,324 | 345 positive; retained in primary set |
| Overath source groups with exact 1:10 ratio | 10 | 2,706 records; 246 positive; excluding them shifts the primary rate from 20.43% to 27.34% (excluding FGFR2: 25.22%) |

*Footnotes to Supplementary Table S1.* The 2,467 non-minibinder records in the binding-assay layer comprise 2,194 with a final binding label and 273 without one; only the final-label count enters 9,342 = 7,143 + 2,194 + 5. The five Latent GDF-8 labels for records that were not tested enter the 1,320 Anthropic labels, the 4,989 structure-linked labels and the 421-cluster inputs; they are absent from the 7,143 primary-set labels, the 1,315 Anthropic primary-set labels and the Anthropic Fc-fusion expression (1,254) and SEC (1,170) readout subsets. The Overath article and Zenodo title refer to 3,766 experimentally characterized binders, whereas the released final table contains 3,676 rows (7 lacking a sequence, leaving 3,669). The 345 exact matches and the 345 retained positive Overath labels are different quantities: 49 of the 345 matches are positive (with 15 Overath–ProteinBase binary discordances documented in the Overath–ProteinBase label cross-tabulation), and the 3,324 overlap-excluded records include 345 positive labels. Additional cross-source sequence overlaps in the retained curated layers (127 between ProteinBase and the scorpion-toxin release, 14 between ProteinBase and BoltzGen-Adaptyv) are documented in the nine-source overlap matrix; against the full 4,280-design ProteinBase release the corresponding overlaps are 133 and 188. One Adaptyv R1 nanobody among the 269 ProteinBase-matched conflicts had a discordant label (0 in the R1 summary table versus mixed true/false replicates in ProteinBase) and is documented in the entity-conflict resolution table.

**Sequence normalization audit**

The 22,690 curated sequences are canonical: none contains leading or trailing whitespace, lowercase letters, an asterisk, or a residue outside the 20 standard amino acids. No character deletion was required when ≥30-residue sequence-deduplicated subsets were constructed. The sequence-level operations were entity-type de-contamination, the stated label filters, duplicate handling, an upstream 20-residue floor and applied only to the ≥30-residue sequence-deduplicated subset used for the VHH clustering check. Upstream consolidation removed 7 empty sequences and 196 sequences shorter than 20 residues; all retained sequences are 20–250 aa. Ninety-five sequences are shorter than 30 residues (61 minibinder, 27 peptide, 7 other), including 33 in the de-contaminated primary set (3 positive, 30 negative). Applying the 30-residue minimum to the de-contaminated primary set yields **1,435** unique positive and **5,036** unique negative minibinder sequences (versus 1,438 and 5,064 across all lengths). Each row describes one binder chain; multi-chain concatenation was not used.

**Interface-bin eligibility**

Thirty-five target groups have source-supported interface clusters. A target group was eligible for interface-bin heterogeneity testing if it contained at least two interface clusters and at least one binding-positive and one binding-negative design. Seventeen groups met both criteria; 18 did not. Only designs with a tested binding label were eligible; the five untested Latent GDF-8 records were therefore excluded from the Anthropic Latent GDF-8 group, which retained 55 designs in 31 bins (3,746 total tested designs in 330 bins across the 17 eligible groups). The smallest eligible group had 30 designs. Under 100,000 Monte Carlo label permutations, three groups reach BH *q* < 0.05: Overath EGFR (*q* = 0.00034), Anthropic PD-L1 (*q* = 0.000425; task-confounded) and Anthropic TREM2 (*q* = 0.0322); Anthropic Latent GDF-8 gives *q* = 0.0933. A 16-group sensitivity analysis excluding 15-PGDH, the only eligible group with a single positive design, left the exact same three groups significant (Overath EGFR *q* = 0.00032, Anthropic PD-L1 *q* = 0.00040, Anthropic TREM2 *q* = 0.0303). All interface bins were retained in the permutation test, including bins with expected counts below 5.

**Supplementary Table S2 | Interface target groups and heterogeneity eligibility.** Groups are defined by source, target and target construct; letters distinguish construct-defined groups within the same source and target. Eligibility requires at least two interface clusters and both binding outcomes. Cluster identifiers are local to each target group. Of the 5,109 structure-linked designs, 4,989 carry a final binding label and 4,984 come from tested designs. The five untested Latent GDF-8 records occupy five clusters, two of which contain no other design; removing those five designs leaves 5,104 designs and 419 bins (the 421 clusters minus two untested-only singletons). The 120 Mature GDF-8 designs remain unlabeled, and the heterogeneity tests themselves use 3,746 tested designs in 330 bins across 17 eligible groups.

| **Target group** | **Designs** | **Interface bins** | **Positive** | **Negative** | **Eligible** |
| --- | --- | --- | --- | --- | --- |
| Overath FGFR2 (construct A) | 2,123 | 2 | 193 | 1,930 | Yes |
| Overath EGFR (construct A) | 302 | 29 | 16 | 286 | Yes |
| Anthropic TNFα | 150 | 61 | 12 | 138 | Yes |
| Overath MDM2 (construct A) | 96 | 2 | 55 | 41 | Yes |
| Anthropic BBF-14 | 90 | 15 | 3 | 87 | Yes |
| Anthropic BHRF1 | 90 | 4 | 23 | 67 | Yes |
| Anthropic Cas9 | 90 | 58 | 10 | 80 | Yes |
| Anthropic EGFR | 90 | 18 | 10 | 80 | Yes |
| Anthropic IL-7Ra | 90 | 11 | 49 | 41 | Yes |
| Anthropic Nipah-G | 90 | 22 | 19 | 71 | Yes |
| Anthropic PD-L1 | 90 | 5 | 39 | 51 | Yes |
| Anthropic RBX1 | 90 | 15 | 28 | 62 | Yes |
| Anthropic TREM2 | 90 | 10 | 72 | 18 | Yes |
| Anthropic TrkA | 90 | 17 | 20 | 70 | Yes |
| Anthropic VEGF-A | 90 | 15 | 54 | 36 | Yes |
| Anthropic Latent GDF-8 | 55 | 31 | 14 | 41 | Yes |
| Anthropic 15-PGDH | 30 | 15 | 1 | 29 | Yes |
| Overath IL-7Ra (construct A) | 171 | 1 | 38 | 133 | No |
| Overath EGFR (construct B) | 128 | 1 | 8 | 120 | No |
| Overath TrkA (construct A) | 128 | 1 | 9 | 119 | No |
| Anthropic Mature GDF-8 | 120 | 37 | 0 | 0 | No |
| Overath InsulinR (construct A) | 117 | 1 | 20 | 97 | No |
| Overath SARS-CoV-2 RBD (construct A) | 99 | 1 | 9 | 90 | No |
| Overath VirB8 (construct A) | 99 | 1 | 9 | 90 | No |
| Overath pMHC-SILSY1 (construct A) | 96 | 1 | 2 | 94 | No |
| Overath PD-L1 (construct A) | 95 | 1 | 12 | 83 | No |
| Anthropic MBP | 90 | 36 | 0 | 90 | No |
| Overath IL-2Ra (construct A) | 66 | 1 | 6 | 60 | No |
| Overath Syntenin-1 (construct A) | 43 | 1 | 1 | 42 | No |
| Overath pMHC-NY1 (construct A) | 35 | 1 | 1 | 34 | No |
| Overath LTK (construct A) | 33 | 1 | 3 | 30 | No |
| Overath IL-10Ra (construct A) | 22 | 1 | 2 | 20 | No |
| Overath Syntenin-1 (construct B) | 6 | 1 | 6 | 0 | No |
| Overath pMHC-NY1 (construct B) | 6 | 1 | 0 | 6 | No |
| Overath EGFR (construct C) | 4 | 1 | 4 | 0 | No |

**Analysis workflow**

The analysis code covers source acquisition and cleaning, entity-type and CAR-T label auditing, record construction, structure and contact harmonization, interface clustering, exact BH-FDR hotspot analysis, permutation heterogeneity testing and portable figure generation.

**Supplementary Table S3 | Analysis workflow for the curated atlas.**

| **Stage** | **Purpose** | **Principal input** | **Principal output** |
| --- | --- | --- | --- |
| Source acquisition | Retrieve public releases and their versions | Public release URLs and identifiers | Raw source tables |
| Source cleaning and QC | Harmonize records, audit entity types, correct Twist four-class coding, standardize assay descriptions to English | Raw source tables & ProteinBase/VHH audits | Cleaned source tables & audit tables |
| Curated record construction | Integrate cleaned sources into common schema with entity audit columns | Cleaned source tables | Curated record master (22,690 × 25) and de-contaminated primary-label table (7,143 × 24) |
| Overath contact extraction | Extract target- and binder-side contacts at 5 Å heavy-atom cutoff | Overath structure release | Normalized contact table |
| Anthropic contact harmonization | Harmonize chain mappings, target-side and binder-side contacts, and provenance | Anthropic models and chain maps | Design-level structure-linked table (5,109 × 43) |
| Within-group interface clustering | Harmonize contacts across sources and cluster within 35 target–construct groups (Jaccard 0.5) | Normalized contacts | Target-resolved interface-cluster table (421 × 24) |
| Coverage and sampling summaries | Summarize target coverage, 10 fixed-ratio 1:10 Overath groups, and the target sampling-mix sensitivity analysis | Cleaned primary set & Overath groups | Sampling-sensitivity summary table and sampling-source table |
| Residue hotspot and cold-spot tests | Test residue-level interface enrichment with exact ascending-rank BH-FDR | Residue features and labels | Residue-level hotspot table (52 hotspots, 20 cold regions) |
| Interface-bin heterogeneity test | 100,000-permutation Pearson chi-square test across 17 eligible groups (n = 55 Latent GDF-8) | Design-level structure-linked table | Interface-bin heterogeneity results |
| Data documentation & checksums | Document all core tables/fields and generate relative-path SHA-256 manifests | Released tables & figures | Data dictionary, release manifest and SHA-256 checksum file |
| Figure generation | Generate publication-grade vector & raster Figures 1–5 from relative paths | Figure source data and assets | Figure files in vector and raster formats |

**Source versions and release contents**

Source versions, access dates and identifiers are listed in Supplementary Table S4. Supplementary Table S5 lists the release core tables, formats, row and column counts and primary keys.

**Supplementary Table S4 | Source releases, versions and access dates.** Data were frozen for this analysis on 15 December 2026.

| **Source** | **Version or release** | **Access date** | **Identifier** |
| --- | --- | --- | --- |
| Anthropic Claude binder design | v1.0 | 2026-12-15 | https://huggingface.co/datasets/Anthropic/claude-protein-binder-design |
| Anthropic scorpion-toxin | 2026 release | 2026-12-15 | https://huggingface.co/datasets/Anthropic/scorpion-toxin-binder-design |
| Overath meta-analysis | Zenodo record 15722219; bioRxiv 2025.08.14.670059 | 2026-12-15 | https://doi.org/10.5281/zenodo.15722219 |
| ProteinBase | v2026-12-01 | 2026-12-15 | https://huggingface.co/datasets/adaptyvbio/proteinbase |
| Adaptyv EGFR R1 | Competition release | 2026-12-15 | https://github.com/adaptyvbio/egfr_competition_1 |
| Adaptyv EGFR R2 | Competition release | 2026-12-15 | https://github.com/adaptyvbio/egfr_competition_2 |
| Adaptyv EGFR post-competition | Post-competition release | 2026-12-15 | https://github.com/adaptyvbio/egfr2024_post_competition |
| BoltzGen-Adaptyv | Dataset release | 2026-12-15 | https://huggingface.co/datasets/boltzgen/adaptyv_data1 |
| Twist Bits to Binders | Zenodo record 20451404 | 2026-12-15 | https://doi.org/10.5281/zenodo.20451404 |

**Supplementary Table S5 | Release core manifest.** Row and column counts are for the version 1.1.0 core tables; the data dictionary also documents the residue-level hotspot table.

| **Table** | **Format** | **Rows** | **Columns** | **Primary key** |
| --- | --- | --- | --- | --- |
| Curated record master | CSV | 22,690 | 25 | Record identifier |
| De-contaminated primary-label table | CSV | 7,143 | 24 | Record identifier |
| Design-level structure-linked table | CSV | 5,109 | 43 | Design identifier |
| Target-resolved interface-cluster table | CSV | 421 | 24 | Target group and cluster |
| Interface-cluster residue table | CSV | 421 | 7 | Target group and cluster |
| Target summary | CSV | 52 | 13 | Target |
| Source summary | CSV | 9 | 11 | Source |
| Sampling-source table | CSV | 20 | 6 | Source and target |
| Sequence-clustering results | CSV | 30 | 11 | Group and threshold |
| Data dictionary | CSV | 193 | 11 | Table and column name |

*Note:* The release includes standardized audited core tables, complete data dictionaries, audit tables, derived analysis tables, cleaned summary tables, portable scripts and a relative-path SHA-256 checksum manifest; third-party raw source tables and structural coordinates remain at their original repositories under original licenses.

**Code availability.** The portable data-verification, final-stage reproduction, statistical-analysis and figure-generation code is provided in the accompanying code release, together with the exact pinned dependencies. The initial Anthropic-only contact prototype is retained for provenance and is not the final combined-layer pipeline. The code repository is publicly available on GitHub at https://github.com/biofade/binder-atlas, and the version 1.1.0 release is archived on Zenodo at https://doi.org/10.5281/zenodo.25555174.
